# Lymphocyte and epithelial contributions to CDKN2A expression in colorectal cancer: a single-cell and bulk tissue study

**DOI:** 10.64898/2026.12.09.772715

**Authors:** Amin Nasr, Elahe Amirpoor, Amir Hossein Rajabi, Mohammad Amin Shirazi, Amirhossein Jafarnezhad, Bita Behrouzi, Mohammad Amin Malekraeisi, Samaneh Zafarabadi, Saeed Soleyman-Jahi, Siavash Khaki, Alireza Parnian, Mohammad Karami, Tina Behrouzi

## Abstract

Lymphocytes accounted for most recovered CDKN2A transcripts in 12 of 16 colorectal tumors. We analyzed 47,808 single cells from 16 tumors and seven adjacent mucosal samples, estimated expression within each cell population, and compared tissues using models clustered by patient. CD4^+^ T cells had a 4.99-fold higher transcript rate in tumors than in normal mucosa (95% confidence interval 1.55–16.09). Malignant epithelial cells, identified from inferred chromosome-scale copy-number profiles without using *CDKN2A* counts, had an estimated rate 3.83 times that of normal epithelium (95% confidence interval 0.98–14.95, P = 0.052). The interval narrowly included one. Six tumors met the classification criteria, and only two patients provided both tissue types for this comparison. In a separate colon cancer cohort, higher bulk *CDKN2A* expression had an uncertain association with overall survival after adjustment for age and stage (hazard ratio 1.23 per standard deviation, 95% confidence interval 0.98–1.55). The adjusted hazard ratio was 1.07 (0.79–1.45) in the independent microarray validation subset. Lymphocytes and malignant epithelium both contributed *CDKN2A* RNA to the dissociated specimens. A bulk measurement alone cannot determine how much either population contributed in an individual patient.

## Introduction

Clinical studies have reached different conclusions about *CDKN2A* in colorectal cancer. Among 902 colorectal cancers, Shima and colleagues found that associations of promoter methylation and loss of p16 staining with overall survival weakened after adjustment for clinical and molecular factors [1]. Kitamura and colleagues, studying resected tumors with low promoter methylation, found that patients with higher p16 messenger RNA expression had poorer survival [2]. These measurements capture different aspects of the same locus. *CDKN2A* encodes both p16INK4a and p14ARF, and gene-level RNA counts do not distinguish the two products [3].

The cellular origin of the measurement adds a second uncertainty. Peripheral blood T cells express p16INK4a, and their expression rises with age [4]. In colorectal cancer, stromal cells contribute to expression signatures associated with prognosis, and epithelial states can vary within a single bulk molecular subtype [5, 6]. Even if malignant cells express more *CDKN2A* than normal epithelium, a numerous lymphocyte population could still account for much of the RNA recovered from a tumor.

Our primary biological question was which cell populations contribute *CDKN2A* RNA in colorectal tumors and whether their expression differs from that in adjacent normal mucosa. To answer it, we used a single-cell atlas [7] to measure both each population’s share of recovered transcripts and its own transcript rate. The prespecified primary statistical test compared copy-number-defined malignant epithelium with normal mucosal epithelium. We then used independent bulk data to ask how much estimated immune abundance altered the association between tissue-level *CDKN2A* expression and survival.

## Materials and methods

### Study design, specimens and ethics

We performed a secondary, cross-sectional analysis of GSE200997 with supporting analyses of two longitudinal colon cancer cohorts. The atlas investigators enrolled patients with untreated, resectable colorectal cancer at Rush University Medical Center and processed the specimens on the 10x Genomics 5′ platform. Of 16 tumors and eight adjacent mucosal specimens initially collected, one mucosal specimen failed the original quality checks. The public matrix contains 49,859 cells from 16 patients and seven matched mucosal specimens [7]. Sample size was determined by available specimens. The original study reported written informed consent and Rush University institutional review board approval (No. 15021301) [7]. The current analysis used public de-identified data and involved no new recruitment or specimen collection.

### Cell annotation

We removed predicted doublets with Scrublet within each specimen and excluded cells with at least 20% mitochondrial UMIs (unique molecular identifiers) [8]. We retained raw counts for expression analyses. For clustering in Scanpy [9], we normalized counts to 10,000 per cell, log-transformed them and selected variable genes across samples. We excluded *CDKN2A, CDKN2B* and *CDKN2B-AS1* from clustering and copy-number inference. Harmony integrated the first 30 principal components by sample, and Leiden clustering used a 15-neighbor graph at resolution 1.0 [10, 11]. Marker panels identified the broad lineages and their subtypes. We assessed stability across seeds and cell subsamples and compared broad labels with the CellTypist intestinal reference [12, 13]. S1 Appendix describes preprocessing, ambiguous assignments and the agreement denominator.

### Lymphocyte transcript share and within-lineage comparisons

For each tumor we divided the total *CDKN2A* UMIs in T, natural killer (NK), B and plasma cells by the total *CDKN2A* UMIs across all recovered cells. A share above 0.50 defined a lymphocyte majority. This measure depends on both cell recovery and expression within a cell type. Separately, for each specimen and cell population with at least 20 cells, we summed the *CDKN2A* counts and all gene counts. Their ratio, multiplied by 10,000, gives a transcript rate that can be compared between corresponding tumor and mucosal cell populations.

We used sample-level counts to avoid treating thousands of cells from one patient as independent replicates [14]. Poisson generalized estimating equations included a log-library-size offset and an independence working correlation. We clustered observations by patient, used bias-reduced sandwich covariance where estimable and calculated two-sided P values and confidence intervals with a t distribution on the number of patients minus one degree of freedom [15]. The secondary false discovery rate (q) used the Benjamini–Hochberg procedure across all estimable secondary epithelial and non-epithelial contrasts [16]. We also examined whether adjustment for an index of epithelial RNA in T and NK cells changed their estimated tumor-to-mucosa ratios. The index and exploratory marker comparisons are described in S1 Appendix.

### Copy-number classification and the primary epithelial comparison

We estimated chromosome-scale copy-number variation (CNV) from coordinated gene expression in neighboring genomic windows [17]. An epithelial cell’s classification depended on the magnitude of its CNV signal and its correlation with a sample-specific consensus profile. We set aside normal epithelial cells for threshold calibration and excluded *CDKN2A* and neighboring genes to avoid using the outcome to assign malignancy. The initial rule required both measures to exceed high cutoffs. The analysis team revised that rule after inspecting copy-number profiles because it classified cells with coherent chromosomal changes as CNV-low. The original analysis record states that this change preceded examination of the *CDKN2A* results. The revised rule required a score above the normal median and a correlation threshold calibrated to yield at most 1% CNV-high calls in normal epithelium.

An evaluable tumor required at least 20 CNV-high epithelial cells comprising at least 10% of its epithelium. Only these CNV-high cells entered the malignant group. Epithelial cells from tumors below the threshold remained indeterminate. The primary two-sided test at α = 0.05 compared malignant and normal mucosal epithelium across all eligible specimens, allowing partial pairing. The original strict rule and ten other sensitivity specifications are reported in S1 Appendix. A separate secondary comparison included all tumor epithelium regardless of CNV profile. Exact sign-flip tests used available pairs.

### Supporting bulk and methylation analyses

We modeled overall survival in TCGA colon adenocarcinoma (TCGA-COAD) and the original discovery and validation subsets of GSE39582 [18, 19]. We report Cox proportional hazards ratios per standard deviation of *CDKN2A* expression. The clinical model included age and stage in TCGA and age, sex and stage in GSE39582. We compared the clinical model with one adding a composite of five MCP-counter lymphocyte scores [20]. Separate paired analyses examined eight methylation sites in TCGA colon and rectal adenocarcinoma. Cohort definitions, assay details, tumor-purity analyses [21] and full bulk estimates are in S1 Appendix. Reporting follows the STROBE framework [22].

## Results

### Cell recovery and annotation

Quality control retained 47,808 cells across 23 samples. Broad-lineage labels agreed with the independent intestinal reference for 97.5% of comparable assignments (Cohen’s κ = 0.96). Finer distinctions between lymphocyte states were less stable across clustering specifications (S1 Appendix). Fig 1 shows how the annotated populations were distributed across the atlas.

**Fig 1.**
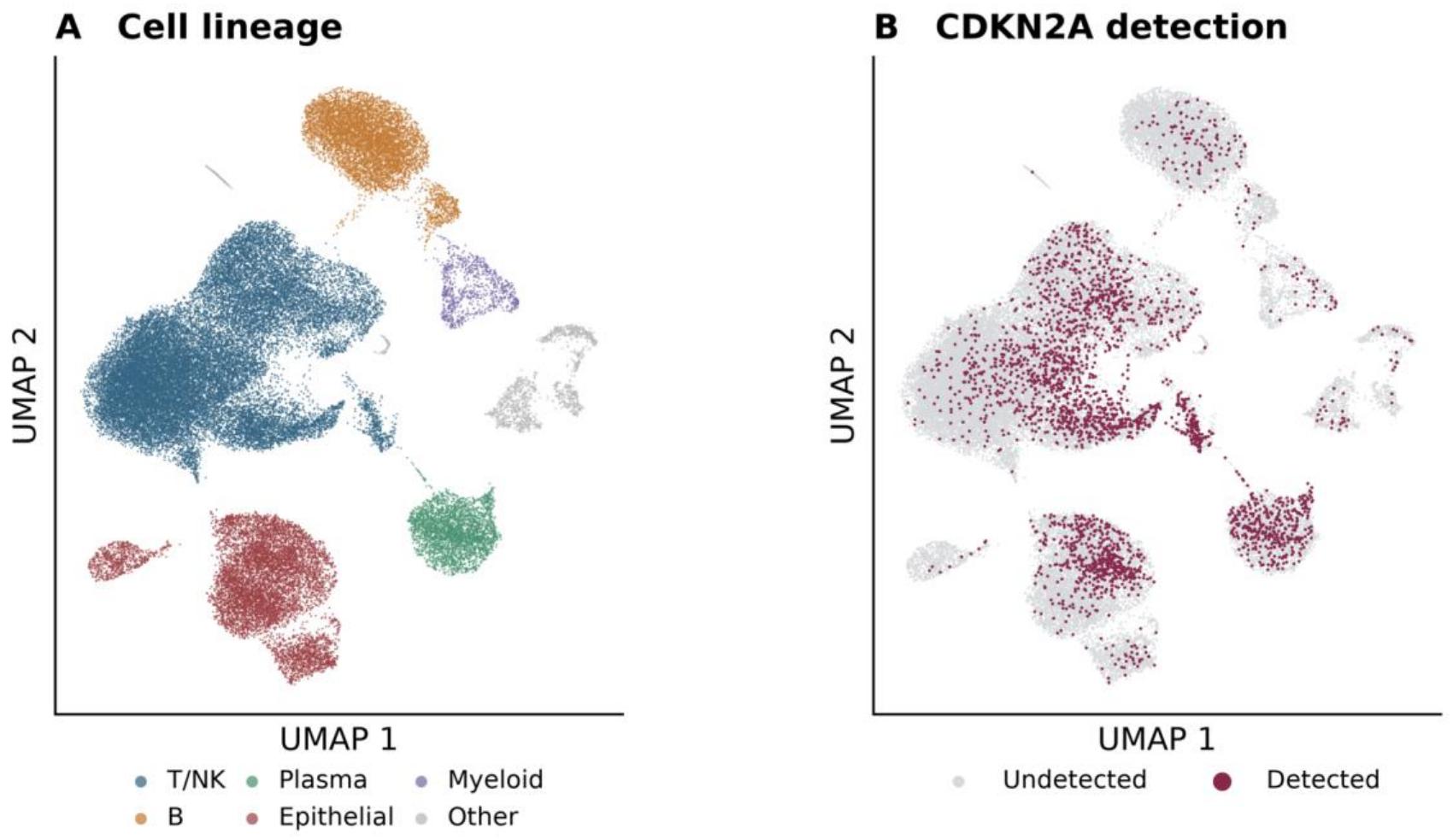
Cell populations and *CDKN2A* detection in the single-cell atlas. The same two-dimensional embedding is shown in both panels. A shows broad cell lineages. B distinguishes cells with at least one captured *CDKN2A* UMI. Cells with zero counts include cells with expression below the assay’s detection limit.

### Lymphocytes contributed most recovered transcripts in most tumors

In 12 of 16 tumors, the summed lymphocyte share exceeded one half of all recovered *CDKN2A* UMIs (Fig 2). The largest relative increase among the major lymphocyte populations occurred in CD4^+^ T cells (rate ratio 4.99, 95% CI 1.55–16.09, q = 0.029). In 7 of 7 eligible patient pairs, the tumor CD4^+^ T-cell rate exceeded the mucosal rate. Table 1 gives the estimates and uncertainty for the other lymphocyte populations.

**Table 1.** Tumor-to-mucosa *CDKN2A* transcript rate by lymphocyte population.

| **Population** | **Patients** | **Samples** | **Rate ratio (95% CI)** | **P** | **q** |
|---|---|---|---|---|---|
| CD4<sup>+</sup> T | 14 | 21 | 4.99 (1.55–16.09) | 0.0109 | 0.0291 |
| CD8<sup>+</sup> T | 14 | 21 | 1.76 (1.09–2.85) | 0.0247 | 0.0396 |
| Regulatory T | 14 | 21 | 2.01 (1.05–3.85) | 0.0378 | 0.0504 |
| Natural killer | 12 | 19 | 1.92 (1.12–3.30) | 0.0219 | 0.0396 |
| B | 13 | 18 | 2.29 (1.72–3.03) | <0.0001 | 0.0003 |
| Plasma | 14 | 19 | 1.19 (0.73–1.92) | 0.4553 | 0.5189 |

**Fig 2.**
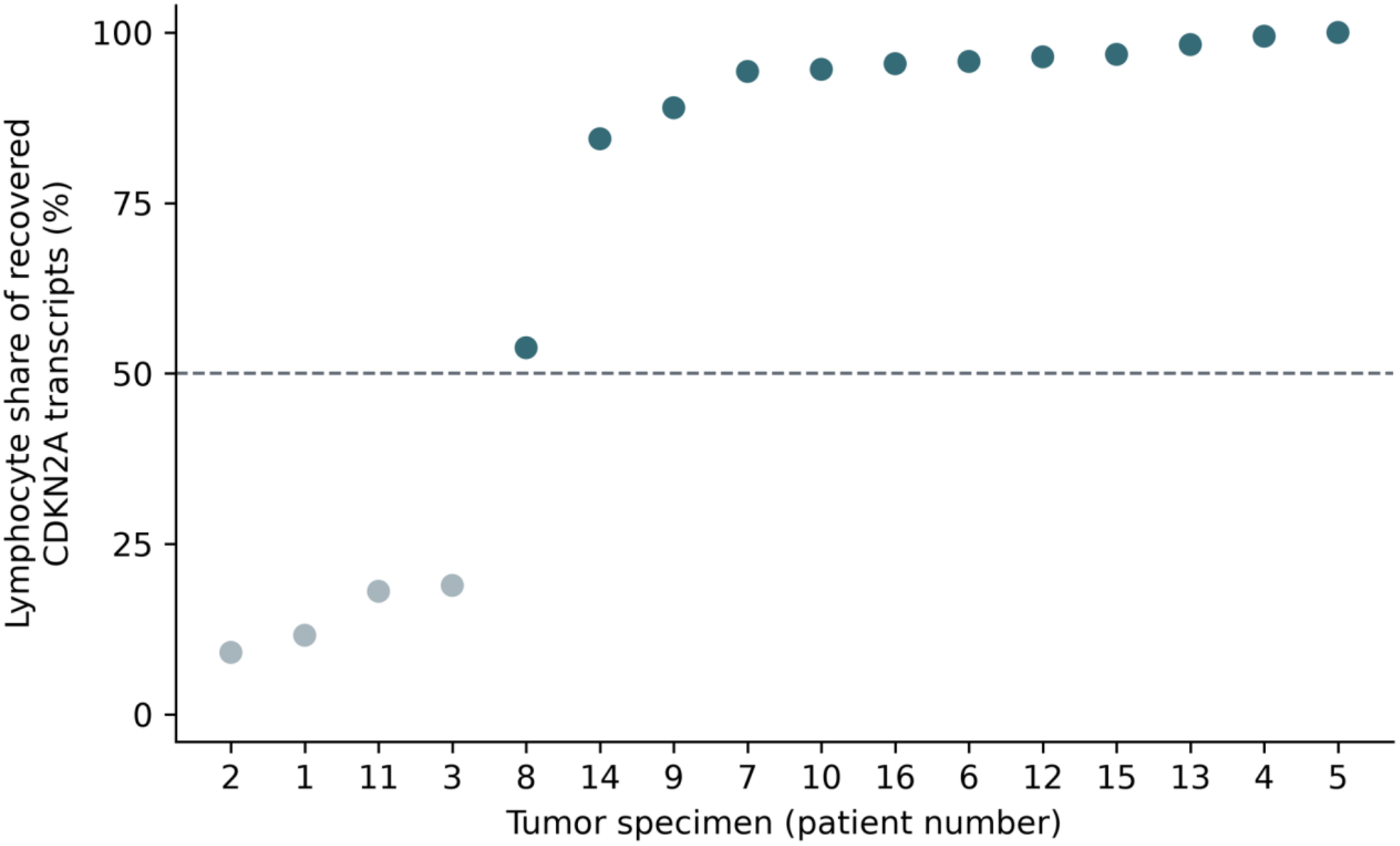
Lymphocyte share of recovered *CDKN2A* RNA in individual tumors. Each point represents one tumor. The denominator is all *CDKN2A* UMIs recovered in that tumor. The dashed line marks 50%. Samples are ordered by share. T, NK, B and plasma cells are combined.

Ratios above one indicate higher transcript rates in tumors. Confidence intervals and two-sided P values use patient-clustered generalized estimating equations. The q values include all estimable secondary comparisons.

Adjustment for epithelial marker RNA gave a CD4^+^ T-cell rate ratio of 4.96. In an exploratory analysis of tumor T/NK cells, *ENTPD1*, which encodes CD39, was detected 11.6 percentage points more often in cells with detectable *CDKN2A* after standardization for library size (13 tumors, q = 0.010). Additional marker results and contamination checks are in S1 Appendix. The measured markers do not identify the antigen specificity or functional state of individual cells.

### Copy-number profiles and epithelial expression

Six tumors met the CNV criteria, yielding 1,479 malignant epithelial cells. The remaining ten tumors had no sufficiently large CNV-high population. The primary comparison included 11 distinct patients. Only two contributed both malignant and normal mucosal epithelium. The estimated malignant-to-normal rate ratio was 3.83 (95% CI 0.98–14.95, P = 0.052, Fig 3). All 11 sensitivity estimates exceeded one, although 6 confidence intervals included one. S1 Appendix compares the estimates from the two runs. Under the original strict rule the rate ratio was 1.94 (95% CI 0.56–6.66).

**Fig 3.**
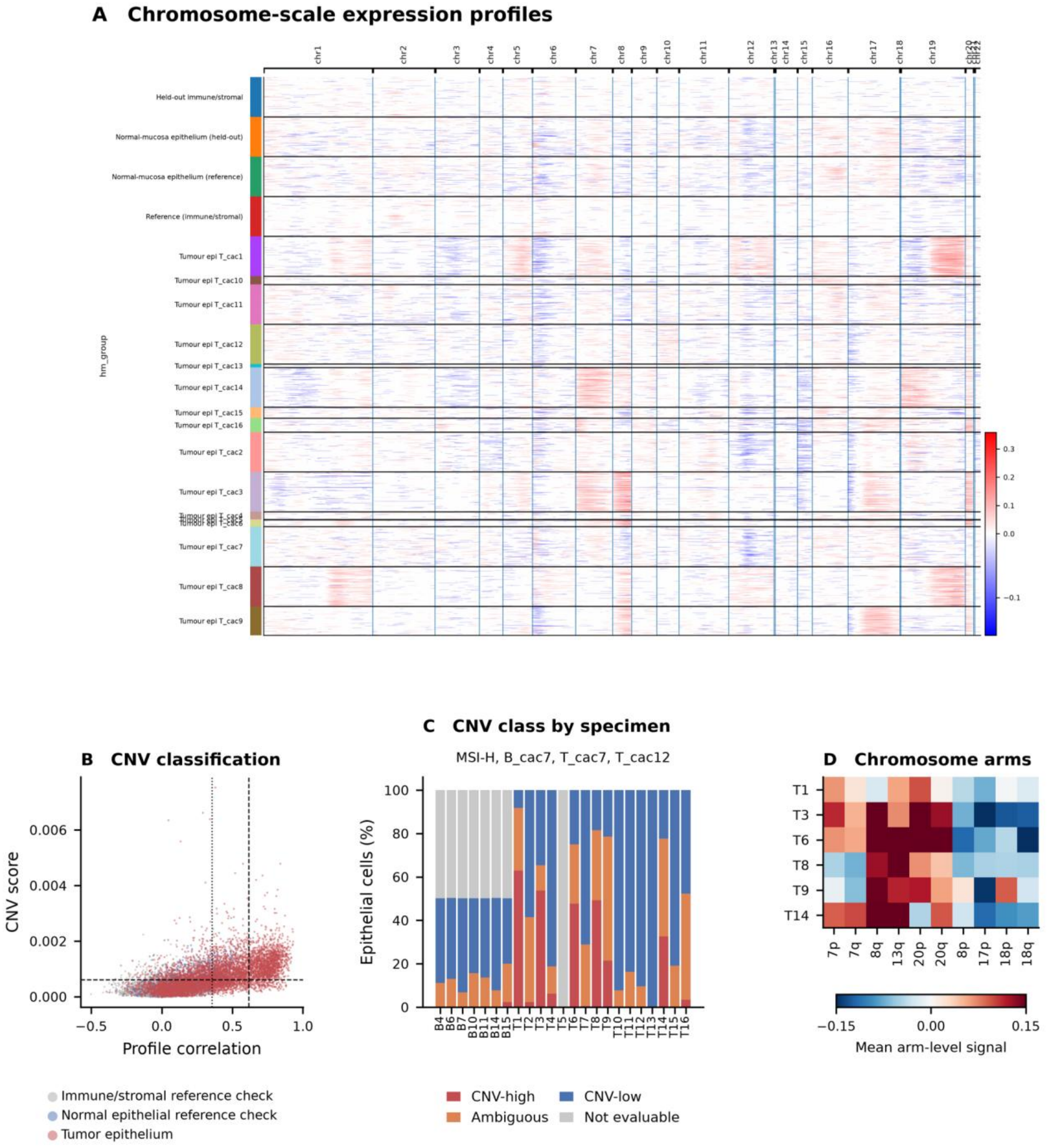
Copy-number profiles and classification of tumor epithelium. A shows inferred chromosomal changes by cell group. B shows the CNV score and correlation with the specimen consensus. Broken lines mark the calling thresholds. C shows the epithelial CNV classes by specimen, with the color key below the plot. B7 denotes adjacent mucosa from patient 7. T7 and T12 denote the two MSI-high tumors. D shows the mean chromosome-arm signal in CNV-defined malignant cells from the six evaluable tumors.

When all tumor epithelium was included, the tumor-to-mucosa rate ratio was 11.94 (95% CI 2.86–49.89, q = 0.009). Expression was higher in 6 of 7 matched pairs. Within evaluable tumors, the comparison of malignant and CNV-low cells was less precise (rate ratio 1.58, 95% CI 0.29–8.52). These contrasts depend on different sets of specimens and answer different biological questions.

### Survival and methylation in bulk tissue

The age- and stage-adjusted hazard ratio for overall mortality in TCGA was 1.23 (95% CI 0.98– 1.55, 263 patients and 61 deaths). In the independent GSE39582 validation subset it was 1.07 (95% CI 0.79–1.45, 117 patients and 40 deaths) after adjustment for age, sex and stage. Adding the lymphocyte score moved the TCGA estimate from 1.23 to 1.21. In pooled GSE39582, the corresponding estimates both rounded to 1.17. The pooled analysis included the discovery subset and therefore provided no independent confirmation. In 45 paired tumor and mucosal specimens, six of eight assayed CpGs showed higher tumor methylation after correction for multiple testing. None met that threshold in the age- and stage-adjusted survival analysis (255 patients, 59 deaths, S1 Appendix).

## Discussion

Lymphocytes were a substantial source of *CDKN2A* RNA in these colorectal tumor samples. Their contribution was visible in two ways. They accounted for most recovered *CDKN2A* molecules in 12 tumors, and CD4^+^ T cells had a higher transcript rate in tumors than in adjacent mucosa. The paired comparisons make a simple difference in the number of T cells an insufficient explanation for the CD4^+^ result. Cells of a given lineage can differ in their expression between tissues even when the lineage contributes a similar fraction of the sample.

A transcript share in a dissociated specimen and an association across bulk tumors describe different quantities. The first depends on cell recovery as well as intracellular abundance. The second asks whether patients with higher *CDKN2A* expression also have higher estimated immune abundance or poorer survival. Adding a lymphocyte score changed the survival estimates little in either bulk series. Those scores measure relative abundance and cannot locate a *CDKN2A* transcript within an intact specimen. The survival cohorts had no corresponding single-cell measurements. Together these data leave open whether the cellular source has any bearing on mortality or on the differences between previous prognostic studies [1, 2].

The epithelial comparison was the designated primary test and also the comparison most constrained by the design. Only six tumors qualified under the revised CNV rule. Only two patients had an evaluable malignant population and a mucosal comparator, so most of the estimate comes from comparisons across patients. The stricter rule reduced the number of evaluable tumors and gave a wide confidence interval. CNV-low epithelial cells can include malignant cells with few detectable chromosomal changes. The classifier was calibrated within the atlas, and matched DNA was unavailable to verify individual cell calls.

Tissue dissociation can favor recovery of lymphocytes and limit recovery of epithelial and stromal cells, as the atlas investigators noted [7]. The lymphocyte majority therefore pertains to the recovered molecules. *CDKN2A* transcripts were sparse, so detection depended in part on the number of molecules captured per cell. The pseudobulk offset accounts for the total library size of each sample and cell group. Variation in cellular RNA content and capture efficiency can still affect whether a low-abundance transcript is detected, especially in the cell-state comparisons. Adding mean library size per cell to the epithelial model yielded an imprecise estimate (rate ratio 4.62, 95% CI 0.06–332.75). The gene-level counts also combine *CDKN2A* isoforms, so they cannot identify p16 protein abundance or diagnose cellular senescence. Marker co-detection in tumor T/NK cells is consistent with the diverse activation states described in colorectal cancer [23], but the analysis lacks functional assays and independent single-cell replication. Spatial RNA measurements or cell-specific protein measurements from the same tumors as the bulk assay would directly test how well the recovered shares represent intact tissue.

## Conclusion

Both malignant epithelium and infiltrating lymphocytes contributed *CDKN2A* RNA in colorectal cancer. CD4^+^ T cells showed a consistent tumor–mucosa difference, and lymphocytes together accounted for most recovered transcripts in 12 tumors. These results identify a cellular ambiguity in bulk *CDKN2A* measurements. The survival analyses leave its independent prognostic value uncertain.

## Data availability

Processed single-cell RNA sequencing data and sample annotations are available through the Gene Expression Omnibus (GEO) under accession GSE200997. Bulk gene expression and clinical data are available under accession GSE39582. TCGA colon and rectal adenocarcinoma data are accessible through UCSC Xena and the NCI Genomic Data Commons. The updated single-cell analysis code is available on GitHub (https://github.com/aminenasrmd/cdkn2a-colorectal-cancer) under the MIT license.

## Acknowledgments

We thank all members of the research team involved in the project *Identification of Candidate Treatment Targets in Colorectal Cancer: A Comprehensive Bioinformatic Analysis*, presented at Digestive Disease Week (DDW) 2024. The idea for the present study originated from that collaborative work, and we are grateful to our colleagues for their contributions and the scientific discussions that helped shape our research question. We also thank the study participants and investigators who made the datasets used in this analysis publicly available.

## Supporting information

**S1 Appendix**. Supplementary methods, sensitivity analyses and bulk cohort results.

