## Supplementary material for "Lymphocyte and epithelial contributions to CDKN2A expression in colorectal cancer: a single-cell and bulk tissue study": S1-Appendix

### S1 Appendix. Supplementary methods and results

#### Single-cell preprocessing and annotation

The unfiltered matrix contained 49,859 cells and 23,828 genes. We recovered 4,019 CDKN2A UMIs in 2,828 cells before quality control. Removing predicted doublets and cells with high mitochondrial content excluded 2,051 cells. The seven patients with matched mucosa were 4, 6, 7, 10, 11, 14 and 15.

We selected up to 3,000 variable genes with batch-aware ranking and excluded mitochondrial, ribosomal, immunoglobulin and T-cell receptor genes from the clustering feature set. We calculated 50 principal components and integrated the first 30. Reference marker panels guided cluster annotation and subclustering. Broad-lineage labels agreed across resolutions 0.5 and 1.0 in 98.5% of cells. Of all cells, 99.2% received comparable broad assignments from both the intestinal reference and the marker method. Unmapped reference labels and unassigned marker labels were omitted from the agreement denominator. The mean adjusted Rand index was 0.675 across seeds and 0.697 across subsamples. Ten of 21 clusters had a mean Jaccard index across ten 80% subsamples drawn without replacement of at least 0.75. Subtype-level estimates should therefore be interpreted more cautiously than the combined lymphocyte share.

For the ambient RNA sensitivity analysis, we used epithelial marker RNA detected in T/NK cells in each specimen as a covariate. This index measures a possible contribution from ambient epithelial RNA. It cannot detect every source of contamination. For the exploratory marker comparison, we standardized detection in cells without detectable CDKN2A to the library-size deciles of positive cells within each specimen. We used paired tumor-level comparisons.

#### Copy-number thresholds and epithelial analyses

We used GENCODE v32 autosomal coordinates, windows of 250 genes and steps of ten. Reference cells comprised normal epithelial and immune/stromal cells. Held-out cells from the same atlas supplied the null distributions. The primary correlation threshold was 0.6160 and the median score floor was 0.000603. Eleven of 1,180 held-out normal epithelial cells (0.93%) met both criteria. Cells that did not meet both criteria with correlations at or below the normal 75th percentile were classified as CNV-low. Other intermediate profiles remained ambiguous. Patients 1, 3, 6, 8, 9 and 14 met the tumor-level criteria. Patients 6 and 14 also supplied normal mucosa. The strict rule retained tumors from patients 1, 3 and 14.

The primary comparison included all eligible tumor and mucosal specimens. Only patients 6 and 14 contributed to both groups. We estimated rate ratios using Poisson generalized estimating equations clustered by patient. All tests in Table A1 are two-sided. The sensitivity analyses use nominal P values.

The malignant versus normal stem/transit-amplifying epithelial comparison and the tumor versus mucosal fibroblast comparison were not estimable because one group had no detected CDKN2A transcripts.

#### Table A1. Sensitivity of the epithelial comparison to model and classification choices

| Specification | Patients | Sample groups | Rate ratio (95% CI) | P |
|---|---|---|---|---|
| Primary malignant vs normal | 11 | 13 | 3.83 (0.98–14.95) | 0.0523 |
| Adjust for log mean library size per cell | 11 | 13 | 4.62 (0.06–332.75) | 0.4440 |
| Adjust for MSI status | 11 | 13 | 2.81 (0.90–8.76) | 0.0702 |
| Minimum 10 cells | 11 | 13 | 3.83 (0.98–14.95) | 0.0523 |
| Minimum 50 cells | 10 | 11 | 3.58 (0.80–16.03) | 0.0865 |
| Immune/stromal calibration | 14 | 18 | 5.28 (1.91–14.59) | 0.0036 |
| Allow 5% joint false positives | 12 | 14 | 3.94 (1.12–13.88) | 0.0355 |
| Strict CNV rule | 9 | 10 | 1.94 (0.56–6.66) | 0.2528 |
| Exclude patient 11 | 10 | 12 | 4.89 (1.12–21.40) | 0.0379 |
| Mitochondrial fraction <10% | 11 | 12 | 7.62 (1.31–44.42) | 0.0281 |
| Microsatellite-stable tumors only | 11 | 13 | 3.83 (0.98–14.95) | 0.0523 |
| Fraction of positive cells | 11 | 13 | 7.66 (2.74–21.42) | 0.0013 |

Each sample group represents one specimen and epithelial population. CNV denotes copy-number variation and MSI denotes microsatellite instability. The primary model uses the log of the total UMI count as its offset. The final row uses the log of the cell count as its offset and the number of cells with detectable CDKN2A as its outcome.

#### All tumor epithelium

In the all-epithelium comparison, the estimated rate ratio was 11.94 (2.86–49.89) across 15 patients. Among the seven matched patients, the tumor rate was higher in six. This analysis includes epithelial populations from tumors without an evaluable CNV-high compartment.

#### Clinical cohorts and survival models

We linked TCGA-COAD expression and clinical records by patient. Each patient contributed one primary tumor. We required a positive observation time, known vital status and measured CDKN2A expression. Death was the event, and living patients were censored at last follow-up. Of 276 eligible patients, 263 had both age and an unambiguous AJCC pathologic stage (I–IV). The clinical model included age and categorical stage.

The TCGA analysis cohort had a median age of 67.1 years (interquartile range 55.4–75.9). Median observed time to death or censoring was 650 days (interquartile range 384–1127). Stage counts were I (44), II (102), III (78), IV (39).

For GSE39582, we used Affymetrix GPL570 probe 207039_at. Models included age, sex and stage (I/II versus III/IV). We analyzed the validation subset independently and stratified the pooled model by subset. In TCGA and each GSE39582 subset, we standardized expression before excluding incomplete clinical records. In the pooled analysis we standardized expression after restricting to complete records.

#### Immune composition and overall survival

MCP-counter scores used the mean log expression of the published RNA-seq gene or platform-specific probe markers. The primary lymphocyte score averaged the standardized T-cell, $CD8^{+}$ T-cell, cytotoxic, NK-cell and B-lineage scores. Gene signatures derived from the single-cell atlas supplied a sensitivity measure. CDKN2A and CDKN2B were excluded from those signatures. ABSOLUTE purity calls were available for 244 TCGA tumors. The lymphocyte score correlated inversely with purity (Spearman $\rho = -0.57$). Ten MCP-counter populations explained 12.3% of in-sample CDKN2A variance in TCGA and 6.7% in pooled GSE39582. Ten-fold cross-validation reduced these estimates to 4.3% and 0.5%.

**Table A2. Overall mortality hazard ratios per standard deviation of bulk CDKN2A expression.**

| Cohort | Patients / deaths | Clinical HR (95% CI) | P | With lymphocyte score, HR (95% CI) | P |
|---|---|---|---|---|---|
| TCGA-COAD | 263 / 61 | 1.23 (0.98–1.55) | 0.0759 | 1.21 (0.96–1.53) | 0.1011 |
| GSE39582 validation | 117 / 40 | 1.07 (0.79–1.45) | 0.6528 | 1.07 (0.79–1.44) | 0.6683 |
| GSE39582 discovery | 434 / 146 | 1.18 (1.01–1.37) | 0.0410 | 1.18 (1.01–1.37) | 0.0403 |
| GSE39582 pooled | 551 / 186 | 1.17 (1.02–1.34) | 0.0252 | 1.17 (1.02–1.34) | 0.0237 |

HR denotes hazard ratio and CI denotes confidence interval. The pooled model includes both GSE39582 subsets. For each adjustment we compared the change in the CDKN2A log hazard ratio on the same patients. The clinical coefficient minus the immune-adjusted coefficient was 0.014 in TCGA (95% patient-bootstrap interval −0.071 to 0.083) and −0.002 in pooled GSE39582 (interval −0.023 to 0.012). Each interval used 1,000 resamples.

#### Methylation at the CDKN2A locus

We used Illumina HumanMethylation450 beta values from TCGA colon and rectal adenocarcinoma. Primary tumors and adjacent mucosa were paired by patient identifier. We tested the eight specified CpGs by two-sided paired Wilcoxon signed-rank tests. Separate Cox models in the overlapping TCGA-COAD survival sample included standardized methylation, age and stage. Benjamini–Hochberg correction was applied separately within the two families of eight tests.

**Table A3. Paired methylation changes in 45 patients and survival estimates in 255 patients with 59 deaths.**

| 450K probe | Median paired $\Delta\beta$ | Paired P | Paired q | Survival HR (95% CI) | Survival q |
|---|---|---|---|---|---|
| cg00718440 | -0.001 | 0.9505 | 0.9505 | 0.81 (0.46–1.42) | 0.6233 |
| cg03079681 | +0.023 | 0.0013 | 0.0020 | 1.12 (0.87–1.44) | 0.6233 |
| cg04026675 | +0.260 | <0.0001 | <0.0001 | 1.06 (0.81–1.38) | 0.7615 |
| cg07562918 | +0.015 | 0.0071 | 0.0095 | 1.13 (0.89–1.42) | 0.6233 |
| cg10848754 | +0.001 | 0.3206 | 0.3663 | 1.10 (0.88–1.37) | 0.6233 |
| cg12840719 | +0.346 | <0.0001 | <0.0001 | 0.99 (0.75–1.29) | 0.9195 |
| cg13601799 | +0.049 | <0.0001 | 0.0001 | 1.15 (0.88–1.50) | 0.6233 |
| cg14430974 | +0.006 | 0.0001 | 0.0003 | 1.10 (0.88–1.37) | 0.6233 |

$\Delta\beta$ is the median tumor minus mucosa methylation difference. Methylation and gene expression measure different features of the locus.
